# Behavioral and neuroimaging methods reveal improved brain and communication function with novel hearing aid noise management

**DOI:** 10.64898/2026.12.16.774668

**Authors:** Ann C. Eddins, Krista Jung, Matthew Neal, Jonathan Vaisberg, Jinyu Qian, Stefan Launer, David A. Eddins

## Abstract

This study combined simultaneous functional near-infrared spectroscopy (fNIRS), electroencephalography (EEG), and behavioral measures to compare deep neural network noise reduction with traditional noise reduction in a realistic, simulated cocktail-party environment. Twenty-nine experienced hearing aid users completed an 8-week crossover field trial in which the hearing aid devices were configured such that speech in loud noise engaged either the deep-learning or the traditional noise reduction program. During a speech stream segregation task cognitive load was manipulated by varying the lexical frequency of target words presented in a complex diffuse background of café noise, music, and steady-state noise. Outcomes included word-identification accuracy and response latency, 31-channel fNIRS, and 32-channel EEG. Real-world listening preference for hearing aid settings was assessed via small-group turn-taking conversations. Relative to traditional noise reduction, deep neural network noise reduction significantly improved word identification, reduced response latency, attenuated the effect of lexical difficulty on accuracy and reduced oxygenated hemoglobin responses in prefrontal and temporal cortical regions, indicating lower neural demands on cognitive, language, and auditory processing. Concurrent EEG showed greater alpha and gamma activity with deep neural network than with traditional noise reduction, consistent with enhanced selective attention and speech tracking. LEAP results demonstrated a 3.1 to 1 preference for deep neural network over traditional noise reduction These results provide converging behavioral, neurophysiological, and preference-based evidence to support that the tested deep neural network noise reduction program resulted in better listening performance, accompanied by more efficient neural processing, compared to the traditional denoising program. To our knowledge, this is the first field-trial study to show brain-function benefits associated with deep neural network noise reduction in commercially available hearing aids for hearing impaired listeners.

## Introduction

Few chronic health conditions are as widespread, yet as underrecognized, as hearing loss. In the United States, hearing loss is the third most common chronic physical condition, with a prevalence approximately twice that of diabetes or cancer (CDC). Globally, more than 1.5 billion people suffer from hearing loss. For those with hearing loss, the number one complaint and disability is communication in noisy environments, such as carrying on a conversation in a workplace, restaurant, social gathering, or hospital room. Thus, effective noise reduction technologies in wearable hearing aids are paramount. Although traditional noise reduction (T_NR_) approaches have been effective in improving listening comfort, evidence for corresponding improvements in speech perception in noise has remained limited. More recently, deep-learning approaches have shown promise for overcoming this limitation (Dong et al, 2024; Brons et al., 2014; Desjardins & Doherty, 2014; Reinten et al., 2021). The current study focuses on the potential benefit from novel deep neural network noise reduction (DNN_NR_) technology (i.e., Diehl et al., 2023) available in a commercial hearing aid. The approach uses a multimodal assessment combining behavioral outcomes and neuroimaging techniques.

Understanding speech in noisy, multi-talker environments—the classic cocktail-party problem— can be difficult for listeners with clinically normal hearing and is especially challenging for those with hearing loss. Degraded speech input can require greater allocation of attention and cognitive resources, contributing to listening effort and, when demands are sustained, listening-related fatigue (McGarrigle et al., 2014; Pichora-Fuller et al., 2016). Thus, effective noise reduction technology has the potential to improve the communicative and cognitive function of persons with and without hearing loss. Relative to unaided listening, hearing aid amplification generally improves audibility and speech perception in background noise for persons with hearing loss and can even reduce behavioral indices of listening effort (Hornsby, 2013). Directional microphone technology onboard hearing aids can improve speech-in-noise performance, by selectively amplifying sounds more from some directions and less from other locations, as long as the desired speech sound is in the region of greater amplification (Ricketts, 2001). This improvement is generally greater under well-controlled laboratory conditions and less under real-world listening conditions. However, the additional benefit provided by advanced signal-processing strategies such digital noise reduction is rarely associated with improved speech-recognition scores. T_NR_ algorithms may improve comfort, reduce noise annoyance, or lower listening effort without producing corresponding gains in intelligibility (Brons et al., 2014; Desjardins & Doherty, 2014; Reinten et al., 2021). More recent advances in hearing aid signal processing approaches grounded in artificial intelligence (AI) have seen increased use across the hearing aid industry as a means of improving speech-in-noise perception. Specifically, DNN_NR_ offers a data-driven alternative to conventional algorithms that estimate speech and noise using predefined acoustic rules. Trained on large collections of noisy speech, DNN_NR_ systems can learn features that distinguish speech from competing sounds and suppress noise while attempting to preserve speech cues.

Recent studies have demonstrated improved speech-in-noise intelligibility with DNN_NR_ under controlled conditions (Diehl et al., 2023; Saoji et al., 2024), while ecological momentary assessment suggests that DNN_NR_ -based processing may stabilize listening satisfaction across changes in real-world background noise (Christensen et al., 2024). Nevertheless, benefits vary with the algorithm, comparison condition, acoustic scene, and listener, and relatively little is known about how real-time DNN_NR_ affects the underlying neural systems that support auditory attention, language processing, and listening-related cognitive demand among hearing aid users. Listeners can maintain similar levels of speech-recognition performance across listening environments varying in complexity of auditory distractors by allocating different amounts of attention, working memory, or effort. The Framework for Understanding Effortful Listening (FUEL) defines listening effort as the deliberate allocation of mental resources to overcome obstacles during goal-directed listening and emphasizes that effort reflects the interaction among task demands, cognitive capacity, and motivation (Pichora-Fuller et al., 2016). The Ease of Language Understanding (ELU) model likewise proposes that when degraded or distorted input does not readily match stored phonological representations, listeners rely more heavily on explicit working-memory processes to resolve the mismatch and reconstruct the intended message (Rönnberg et al., 2019). Hearing-aid processing may therefore provide meaningful benefit by increasing the quality of the speech representation and reducing the resources required for successful communication, even when changes in recognition accuracy are modest.

Listening effort is multidimensional and cannot be characterized adequately by a single outcome. Subjective ratings may be used to characterize perceived difficulty or degree of exertion, whereas response latency and dual-task performance index behavioral consequences of allocating limited processing resources. Physiological and neuroimaging measures provide complementary information about the neural systems engaged during task performance. Because these measures differ in their underlying assumptions and sensitivity to acoustic demand, motivation, and individual capacity, they need not covary (McGarrigle et al., 2014; Pichora-Fuller et al., 2016). Converging behavioral, experiential, and neural outcomes can therefore provide a more complete account of hearing-aid benefit than any measure alone.

Electroencephalography (EEG) and functional near-infrared spectroscopy (fNIRS) offer complementary approaches for examining the neural processes that support speech-in-noise perception. EEG is a well-established neuroimaging method that records electrophysiological activity with millisecond temporal resolution and can characterize oscillatory dynamics associated with auditory attention and task demand, although the direction of change and interpretation of band-limited effects can depend on task and analysis choices (Dimitrijevic et al., 2019). Recent studies evaluating effects of hearing aid signal processing have shown oscillatory changes in EEG associated with listening effort and auditory–cognitive processing. For example, directional microphone (e.g., Winneke et al., 2020; Slugocki et al., 2024) and directional microphone technology plus noise reduction (e.g., Bernarding et al., 2017) signal processing features have been associated with reduced listening effort and observed as reduced alpha power in frontocentral (Winneke et al., 2020) and centroposterior cortical regions (Slugocki et al., 2024).

In contrast, fNIRS is a relatively new neuroimaging approach that measures task-related changes in oxygenated and deoxygenated hemoglobin using near-infrared light over the superficial cortex. fNIRS is compatible with hearing aids, making it useful for assessing hemodynamic responses attributed to differences in hearing aid processing. Early research in this area has established that fNIRS-measured hemodynamic responses in the prefrontal cortex are sensitive to differences between unaided and aided listening (Rovetti et al., 2019; Vaisberg et al., 2024) and between hearing aid processing conditions (Vaisberg et al., 2025). Despite these effects, fNIRS remains a relatively new methodology in hearing aid research, motivating its integration with more established neurophysiological methods like EEG. Simultaneous EEG–fNIRS can link rapid neural dynamics with slower regional hemodynamic responses recorded during the same listening events and is beginning to be used more broadly in multimodal neuroimaging (Li et al., 2022). Convergence across these measures may therefore strengthen the interpretation of fNIRS findings while providing a more comprehensive account of the neural mechanisms underlying hearing-aid benefit.

The present study compared an DNN_NR_ strategy implemented in a commercially available hearing aid to a T_NR_ strategy in the same device. Although both approaches are associated with listening benefits, DNN_NR_ is associated with higher signal to noise ratios (SNR; Ashkanichenarlogh et al. 2025) and superior speech-intelligibility outcomes (Diehl et al., 2023; Saoji et al., 2024) relative to T_NR_. During a single speech-in-noise task, target-word identification accuracy and response latency were measured concurrently with fNIRS and EEG, permitting behavioral performance to be interpreted alongside regional cortical hemodynamics and oscillatory activity. Potential improvements in performance or differences in neural processing may not align with factors that lead one to choose one type of signal processing over another. Thus, a live, multi-talker assessment of listening preference provided an additional naturalistic outcome to determine whether listeners who benefit from one type of hearing aid signal processing over the other might also prefer that type of processing. This multimodal design was intended to determine whether the tested DNN_NR_ improves speech understanding and processing efficiency, alters task-related cortical activity, and is preferred during realistic conversation in diffuse background noise.

Participants completed a speech stream segregation task (SSST) in a simulated cocktail-party environment under two hearing-aid conditions. The experimental hearing aid condition combined real-time DNN_NR_ with a fixed-directional microphone strategy, whereas the comparison T_NR_ condition combined adaptive directionality with dynamic noise cancellation. We hypothesized that, relative to T_NR_, DNN_NR_ would support more effective and efficient speech understanding under cognitively demanding listening conditions. We further expected this benefit to be reflected in patterns of cortical activity consistent with reduced listening-related cognitive demand and more effective auditory and language processing. Finally, we anticipated that the advantages of DNN_NR_ would extend beyond laboratory performance to listeners’ preferences during realistic multi-talker communication in diffuse noise.

## Materials and Methods

### Participants

Twenty-nine fluent English-speaking adults with bilateral sensorineural hearing loss were recruited from the greater Orlando, Florida, area. Participants had a mean age of 75.3 years (SD = 8.3) and were experienced hearing-aid users (mean hearing-aid experience = 5.5 years, SD = 4.6). Participant demographic characteristics included 13 female, 15 male, and 1 participant reporting another category. None of the participants had experience wearing the devices evaluated in the present study.

At enrollment, participants completed a comprehensive audiological evaluation that included tympanometry, pure-tone air- and bone-conduction audiometry, and speech-in-noise testing using the Words-in-Noise test (Wilson, 2003; Wilson et al., 2007). Air-conduction thresholds were measured at half octaves from 0.25 to 16 kHz and bone-conduction thresholds from 0.25 to 4 kHz. Participants had bilateral, approximately symmetrical sensorineural hearing loss, with four-frequency pure-tone averages (0.5, 1, 2, and 4 kHz) of 46.8 dB HL (SD = 7.2) for the left ear and 47.4 dB HL (SD = 6.5) for the right ear.

Cognitive status was screened using the Montreal Cognitive Assessment (MoCA; Nasreddine et al., 2005), with a score ≥25 required for inclusion. All participants provided written informed consent and were compensated for their participation. Study procedures were approved by the University of Central Florida Institutional Review Board.

### Study Design and Hearing Aid Conditions

The study used an 8-week randomized, within-subject crossover field-trial design to compare two hearing-aid signal-processing strategies implemented in commercially available hearing aids. The outcomes reported here were obtained during laboratory testing and included (1) target-word identification accuracy and response latency during the SSST, (2) fNIRS responses, (3) EEG responses, and (4) preference during a live conversational listening task.

Participants were fitted bilaterally to NAL-NL2 (Keidser et al., 2011) prescription with the study hearing aids. Closed domes providing limited venting and allowed substantial low-frequency gain. Fittings were verified using an Audioscan Verifit2 system with Speechmap. Verification was performed for speech inputs of 50, 65, and 80 dB SPL, and maximum power output was evaluated.

Two hearing-aid programs were compared. The DNN_NR_ condition incorporated a real-time deep-learning noise-reduction algorithm together with a fixed directional microphone configuration. The T_NR_ condition used a conventional noise-management configuration incorporating adaptive directionality and dynamic noise cancellation.

Participants were randomized to one of two in-field crossover sequences: DNN_NR_ for four weeks followed by T_NR_ for four weeks (DNN_NR_-first) or T_NR_ for four weeks followed by DNN_NR_ for four weeks (T_NR_-first). While treatment sequence was randomized to determine the order of the two 4-week take-home periods, in-lab testing for DNN_NR_ and T_NR_ conditions was also randomized for every participant at baseline, Session 1 (week 4), and Session 2 (week 8).

### Speech Stream Segregation Task

Behavioral performance, fNIRS, and EEG were recorded concurrently while participants completed the SSST. As shown in Figure 1 (bottom left panel), testing was conducted in a sound-attenuating booth with participants seated at the center of a 36-loudspeaker array, approximately 1.15 m from the loudspeakers. Speech stimuli were adapted from the Theo–Victor–Michael corpus described by Helfer and Jesse (2015). Sentences followed the carrier structure, “Theo/Victor/Michael discussed the [Target 1] and the [Target 2] today.” On each trial, the target sentence was presented from one of five randomly selected azimuths (−90°, −45°, 0°, +45°, or +90°). A continuous diffuse background consisting of café noise, music, and steady-state noise was presented at an overall level of 73 dBC through eight spatially distributed loudspeakers positioned at −135°, −90°, −45°, 0°, +45°, +90°, +135°, and 180°. As illustrated in Figure 1 (top panel), trials were presented using an event-related design with jittered stimulus onset (∼1 to 2 s). Each trial lasted approximately 10 s, including the 2 to 3-s sentence and subsequent response interval of 6 to 7 s. Following each sentence, participants identified the two target words sequentially from four alternatives displayed on a touchscreen monitor.

**Figure 1.**
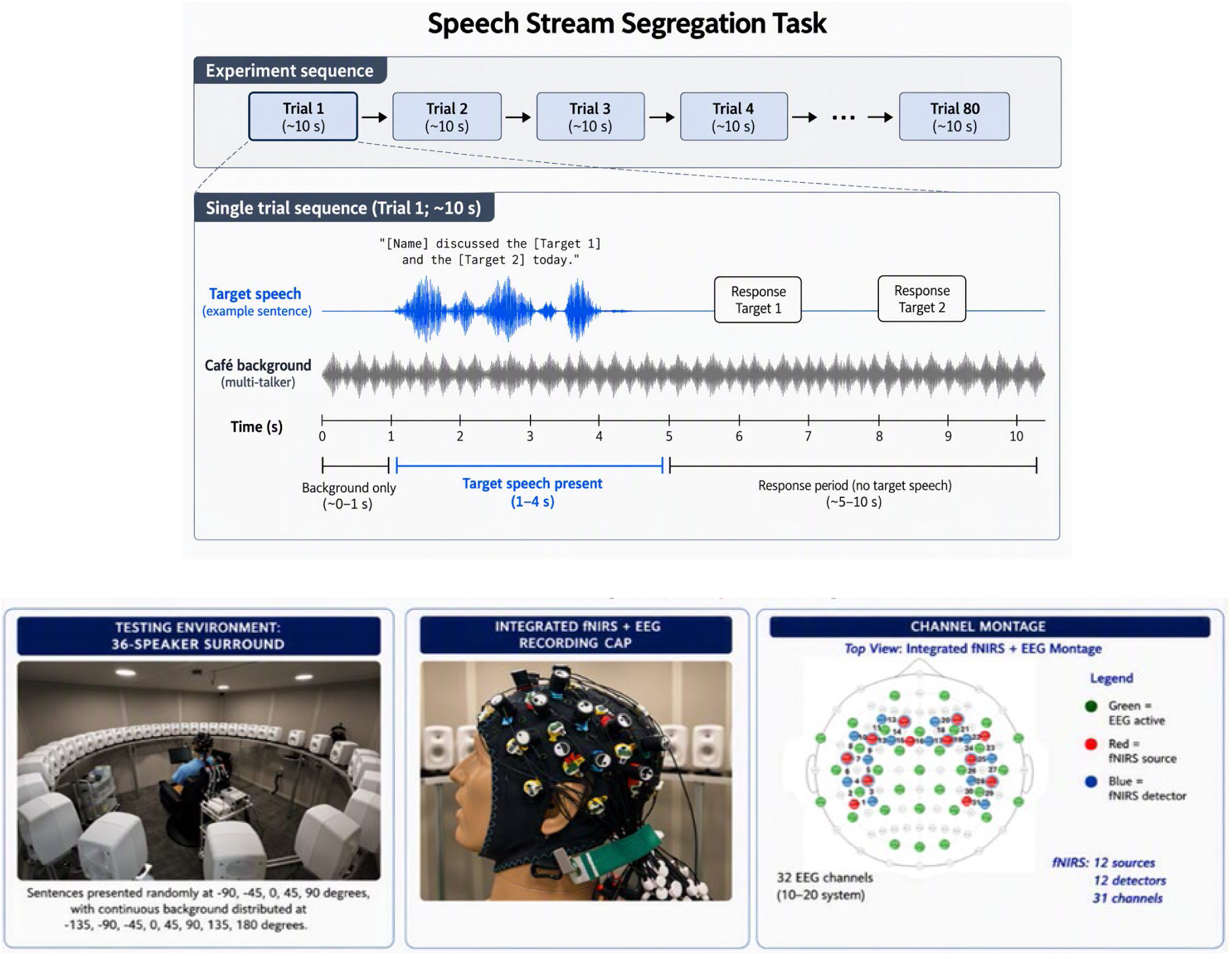
*Top Panel*: Event-related data acquisition paradigm for the Speech Stream Segregation Task (SSST). Experiment sequence used to obtain 80 trials per hearing aid condition with each trial lasting approximately 10s. Single trial sequence including target speech, target word response windows, continuous café background throughout each trial. *Bottom left panel:* Testing environment with 36-speaker array where sentences were presented randomly on each trial at -90, -45, 0, 45, or 90 deg in diffuse background (73 dB overall level) presented via eight distributed speakers (-135, -90, -45, 0, 45, 90, 135, 180). *Middle panel*: Integrated actiCAP with 32 EEG electrodes, 12 fNIRS optode pairs, and 8 short channels is illustrated on a Knowles Electronics Manikin for Acoustic Research (KEMAR) channels. *Right panel*: scalp montage of EEG electrodes (green), optode sources (red), and detectors (blue) with numerical values corresponding to resulting fNIRS channels. Short channel locations indicated by blue circles around red sources.

Before data collection, participants completed practice trials to become familiar with the task. The target-to-background signal-to-noise ratio (SNR) was individually selected for each participant based on pre-testing in both DNN_NR_ and T_NR_ conditions. SNRs were selected that produced approximately 70% correct performance across conditions to reduce the likelihood of floor or ceiling effects while retaining sufficient performance variability to evaluate hearing-aid and lexical-condition effects. For participants in this study, the resulting SNRs were −3, −5, or −6 dB. Once selected, the same ratio was maintained for that participant across all three laboratory sessions and both hearing-aid conditions.

#### Lexical-Frequency Manipulation

Lexical frequency was manipulated to vary lexical processing demands. Based on the stimulus framework of Helfer and Jesse (2015), a corpus of 236 target words was generated with words categorized as frequent or rare. For each sentence, two frequent or two rare target words were randomly selected from the corpus without replacement. A total of 80 trials were completed for each hearing-aid condition, including 40 frequent-word and 40 rare-word trials presented in counterbalanced order.

#### Response Accuracy and Latency

The primary behavioral outcome measures were target-word identification accuracy and response latency. Accuracy was defined as percent correct calculated for each target word within each sentence and then averaged across trials.

Response latency was defined as the interval in seconds between sentence offset and the participant’s touchscreen selection. Response latency for the first target was measured as the time from the end of the sentence to the first target word selection. For the second target, response latency was measured as the time from the first target word selection to the second target word selection. The results present the average response latency across both target words, with incorrect trials included and trials without a response excluded.

Separate linear mixed-effects models were used to analyze identification accuracy and response latency in SPSS Statistics, version 30.0. Fixed effects included in-field sequence (DNN_NR_-first, T_NR_-first), session (baseline, Session 1, Session 2), hearing-aid condition (DNN_NR_, T_NR_), and lexical condition (frequent, rare). The factorial interaction terms specified in the statistical model included the corresponding two-, three-, and four-way interactions among these factors. Participant-specific random intercepts were included to account for repeated observations within individuals. When main effects or interactions warranted follow-up testing, estimated marginal means were compared using pairwise contrasts with Bonferroni adjustment for multiple comparisons. Statistical significance was defined as p < 0.05. Estimated mean differences and 95% confidence intervals are reported to characterize the magnitude and direction of condition effects.

#### Simultaneous fNIRS and EEG Acquisition

fNIRS and EEG were recorded concurrently during the same SSST trials and synchronized to the behavioral task using common event markers. This design permitted behavioral, hemodynamic, and electrophysiological responses to be evaluated under the same DNN_NR_ and T_NR_ listening conditions.

#### fNIRS Acquisition

Continuous wave fNIRS data were acquired using a NIRSport2 system (NIRx Medical Technologies, Glen Head, NY) controlled with Aurora acquisition software (version 2023.9). The fNIRS montage was designed using the fNIRS Optodes’ Location Decider (fOLD) toolbox in MATLAB with the Brodmann atlas option. The montage was designed to provide bilateral coverage of cortical regions associated with auditory, language, and executive processing, including dorsolateral prefrontal cortex (BA9), pars opercularis (BA44), pars triangularis (BA45), superior temporal cortex (BA22), primary and association auditory cortex (BA41/42), angular gyrus (BA39), and supramarginal gyrus (BA40). The montage consisted of 12 sources and 12 detectors forming 31 long-separation channels, with source–detector distances of approximately 30 mm. Eight short-separation channels with source–detector distances of approximately 8 mm were included to characterize superficial physiological signals. Optode positions were referenced to the international 10–20 coordinate system. Figure 2 (bottom middle and right panels) shows the integrated montage for the fNIRS LED-source (red) and detector (blue) optode pairs and the EEG electrodes (green). The short-separation channels are indicated by blue circles around the sources (red).

**Figure 2.**
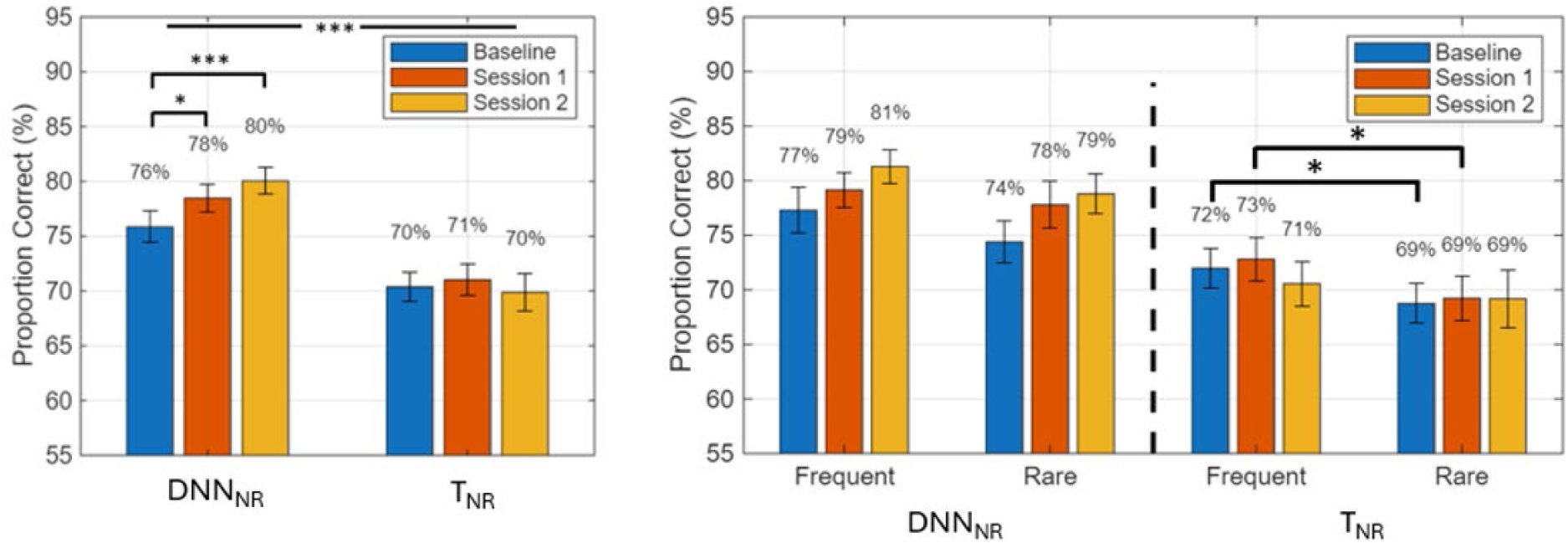
Mean and SEM target word identification accuracy on the SSST across hearing aid condition (DNN_NR_, T_NR_) that are collapsed across lexical conditions (left) and separated by lexical condition (frequent, rare). * <0.05, *** <0.001.

Cap size was selected according to head circumference and nasion–inion and preauricular measurements. Before recording, optode placement and source power were adjusted using Aurora’s real-time signal-quality metrics to optimize optode–scalp coupling and minimize ambient-light contamination. Signal quality was evaluated using the coefficient of variation and other acquisition-quality indicators available in Aurora.

Continuous optical data were acquired at 10.2 Hz using wavelengths of 760 and 850 nm. Behavioral event markers were synchronized with the fNIRS and EEG recordings using custom MATLAB scripts and digital triggers delivered through a Cedrus StimTracker Quad (Cedrus Corporation, San Pedro, CA). Data were exported in SNIRF format for offline processing.

#### fNIRS Data Processing

fNIRS preprocessing and first-level statistical modeling were performed in Satori software (version 2.2, Brain Innovation/NIRX Medical Technologies). Satori uses a graphical user interface (GUI) that supports selection of pre-processing steps such as motion artifact removal, physiological noise detection, and channel selection and removal. After exporting the raw light intensity data from Aurora and uploading it into Satori, the continuous signals were visually inspected within the Satori environment to assess overall data quality and confirm the integrity of recorded channels. All data were spatially registered to the study montage (see Figure 1, bottom right panel) and displayed for visual inspection. The following preprocessing steps were implemented via functions defined in Satori. Raw intensity data were converted to optical density and visually inspected for signal quality. Channel quality was evaluated using a scalp-coupling index (SCI) criterion of 0.75 calculated from signals filtered between 0.5 and 2.5 Hz. Motion-related transients were addressed using Satori’s spike-detection procedure with 10 iterations, a 5-s lag, threshold of 3.5, and influence parameter of 0.5. Detected spikes were corrected using monotonic interpolation. Temporal derivative distribution repair (Fishburn et al., 2019) was subsequently applied to reduce residual motion-related artifacts. Physiological noise was reduced through short separation regression implemented using a general linear model (GLM) in which the highest correlated regressor is used to automatically select channels with artifacts. Temporal filtering was subsequently applied using a 0.01-Hz Butterworth high-pass filter and a 0.4-Hz Gaussian low-pass filter (0.4 Hz) to remove low-frequency drifts and non-hemodynamic related signals (e.g., heart rate). Optical-density signals were converted to changes in oxygenated (HbO) and deoxygenated hemoglobin (HbR) using the modified Beer–Lambert law. The resulting signals were subsequently normalized using a z-transformation (Hupert et al., 2009).

#### fNIRS Statistical Analyses

Task-related hemodynamic responses were estimated using a general linear model (GLM) implemented in Satori. Separate beta coefficients were obtained for HbO, HbR, and HbT for each participant, session, fNIRS channel, hearing-aid condition and lexical condition. We also evaluated potential in-field sequence across participants.

HbO and HbR beta coefficients were exported to SPSS (v. 30.0) for group-level analysis. Linear mixed-effects models were used to evaluate in-field sequence, session, fNIRS channel, hearing-aid condition, and lexical condition as fixed effects and participant included as a random effect. Follow-up comparisons of estimated marginal means were conducted with Bonferroni adjustment where appropriate, with statistical significance defined as p < .05.

Because the principal study question concerned differences between hearing-aid processing strategies, channel-level follow-up analyses focused on DNN_NR_ – T_NR_ contrasts. Anatomical labels assigned to fNIRS channels were based on the cortical projections associated with the source–detector geometry generated using fOLD. These labels represent estimated cortical coverage and should be interpreted within the spatial-resolution and depth-sensitivity limitations of fNIRS.

#### EEG Acquisition

EEG was recorded simultaneously with fNIRS and behavioral performance using Brain Vision actiCHamp Plus amplifiers and a 32-electrode actiCAP system (Brain Products GmbH, Gilching, Germany). Electrodes were positioned according to the international 10–20 system and integrated within the combined EEG–fNIRS montage. Continuous EEG was acquired using Brain Vision Recorder (version 1.2) at a sampling rate of 500 Hz. No digital filtering was applied during acquisition. Event triggers corresponding to SSST trials were synchronized across the behavioral, EEG, and fNIRS recording systems.

#### EEG Preprocessing

EEG data were processed offline in Brainstorm (Tadel et al., 2011) within MATLAB. Continuous recordings were notch filtered at 60 Hz and band-pass filtered from 0.1 to 100 Hz. Ocular and other stereotyped artifacts were identified and attenuated using Brainstorm’s artifact-detection procedures and signal-space projection (SSP). Recordings were additionally inspected visually, and segments containing residual artifacts were marked for exclusion. Data were subsequently re-referenced to the average of the retained electrodes. Preprocessed EEG data were segmented into 4-s epochs relative to the event markers. Epochs were baseline corrected and linearly detrended before time–frequency analysis.

#### EEG Analyses

The preprocessed data were segmented into 4 s epochs relative to the event markers (80 trials per hearing aid condition), baseline corrected, and linear trend removed. To estimate the spectral power in neural oscillations during the SSST task, time–frequency analyses were performed in Brainstorm using complex Morlet wavelets. Spectral power was estimated with 1-Hz frequency resolution and summarized within the following frequency ranges: delta (1–4 Hz), theta (5–7 Hz), alpha (8–13 Hz), beta (14–29 Hz), and gamma (30–50 Hz). For each participant, electrode, hearing-aid condition, and session, spectral power was averaged across the analyzed 4-s epoch to provide a summary measure for each frequency band.

Because the number of usable trials was insufficient to support stable subdivision of the EEG data simultaneously by hearing-aid and lexical conditions, EEG analyses were restricted to comparisons between DNN_NR_ and T_NR_. Lexical-frequency effects were therefore not evaluated in the EEG analyses. Paired t-tests compared spectral power between DNN_NR_ and T_NR_ at each electrode and frequency band separately for baseline, Session 1, Session 2, and the across-session analysis.

EEG findings were evaluated and reported at the sensor level. Electrode labels such as T8, F8, F3, P3, TP10, and FT10 therefore identify scalp recording locations and should not be interpreted as direct localization of activity to specific cortical structures. No EEG source-localization analysis was performed.

### Live Evaluation of Auditory Preference

Preference for the two hearing-aid processing strategies was assessed using a Live Evaluation of Auditory Preference (LEAP) paradigm adapted from Smeds et al. (2021). Testing was conducted in an acoustically controlled room environment designed to approximate a realistic conversational setting while permitting control of background noise and room acoustics.

Participants were seated at a rectangular table with two experimenters and engaged in an approximately 3-min three-person conversation. Conversation topics were selected from predefined prompts such as travel, meals, weather, and local activities. The same café-plus-music-plus-noise background used during the SSST was presented at 73 dBC through eight spatially distributed loudspeakers in a double walled sound treated room (32.6 m^2^) with moderate reverberation.

Participants were blinded to the identity of the two hearing-aid programs, which were labeled numerically on a tablet paired with the hearing aids. During the conversation, participants could switch between DNN_NR_ and T_NR_ as often as desired. At the conclusion of the conversation, each participant indicated which processing configuration they preferred for that listening situation. Participants could also indicate if they had no preference or if they heard no difference. The LEAP was administered at each session after completion of the SSST and simultaneous EEG–fNIRS recordings. LEAP results were analyzed using repeated measures analysis of variance (ANOVA).

## Results

### Behavioral Results

Figure 2 illustrates target word identification accuracy (i.e., proportion correct) on the SSST across test session (baseline, session 1, session 2) and hearing aid condition (DNN_NR_, T_NR_) collapsed across lexical conditions (frequent, rare; left panel) and separated by lexical condition (right panel). A linear mixed model (LMM) examined the fixed effects of participant group, session, hearing aid condition, lexical condition and random effects of participant on performance accuracy. Pairwise comparisons were conducted using marginal means with a Bonferroni correction for multiple comparisons. The results revealed a significant main effect of session (F(2, 297) = 3.58, p=0.029), where overall mean accuracy scores for session 2 (M=75.04, SE=1.71) were significantly higher than baseline (M=73.19, SE=1.71) with a mean difference (MΔ) of 1.85% (95% CI [0.27, 3.68], p=0.045). Main effects of hearing aid condition also were significant (F(1, 297) = 155.62, p<0.001) with overall mean accuracy scores for DNN_NR_ (M=78.22, SE=1.68) being significantly higher than for T_NR_ (M=70.49, SE=1.68) with a MΔ of 7.73% (95% CI [6.51, 8.95], p<0.001). Finally, main effects of lexical condition were significant (F(1, 297) = 15.77, p<0.001) with overall mean accuracy scores for frequent words (M=75.59, SE=1.68) being significantly higher than for rare words (M=73.13, SE=1.68) with a MΔ of 2.46% (95% CI [1.24, 3.68], p<0.001).

To evaluate session effects for each hearing aid condition (see Fig 2, left panel), only DNN_NR_ showed significant mean differences across sessions such that session 1 was greater than baseline (MΔ=2.61, SE=1.07, 95% CI [0.3, 5.19], p=0.047) and session 2 was greater than baseline (MΔ=4.15, SE=1.07, 95% CI [1.57, 6.73], p<0.001) but no significant differences were observed between session 1 and 2, and no significant differences were observed across any sessions for T_NR_ conditions. Additionally, the session by hearing-aid condition interaction was significant, F(2, 297) = 4.62, p = .011. Bonferroni-adjusted contrasts showed higher accuracy with DNN_NR_ than T_NR_ at Baseline, MΔ = 5.55%, 95% CI [3.44, 7.67], p < .001; session 1, MΔ = 7.48%, 95% CI [5.37, 9.59], p < .001; and session 2, MΔ = 10.15%, 95% CI [8.04, 12.26], p < .001.

Figure 2 (right panel) illustrates the effect of lexical conditions on performance accuracy across test sessions for each hearing aid condition. There was no significant difference between frequent and rare word identification accuracy for DNN_NR_ at baseline (MΔ=2.86, CI [-0.13, 5.84], p=0.06), session 1 (MΔ=1.24, CI [-1.75, 4.22], p=0.41) or session 2 (MΔ=2.47, CI [-0.51, 5.46], p=0.10). For T_NR_, however, there was significantly better performance for frequent than rare words at baseline (MΔ=3.22, CI [0.23, 6.20], p=0.03) and session 1 (MΔ=3.56, CI [0.58, 6.55], p=0.02) but not session 2 (MΔ=1.41, CI [-1.58, 4.40], p=0.363). The lack of a difference in performance accuracy for DNN_NR_ on this cognitively demanding lexical task relative to T_NR_ suggests a signal processing advantage of DNN_NR_ that may serve to mitigate the cognitive load during this speech-in-noise perception task.

Figure 3 (left panel) illustrates target word response latency on the SSST across test session (baseline, session 1, session 2) and hearing aid condition (DNN_NR_, T_NR_) collapsed across lexical conditions. The LMM results showed significant fixed effects of hearing aid condition (F(1, 297) = 45.86, p<0.001), in which responses were shorter/faster for DNN_NR_ than for T_NR_, but pairwise comparison analyses showed no significant differences across test sessions for either DNN_NR_ or T_NR_. Figure 3 (right panel) shows the effects of lexical condition by test session for both hearing aid conditions. Response latencies for frequent target words were significantly shorter than those for rare words for both DNN_NR_ (F(1, 297) = 63.08, p<0.001) and T_NR_ (F(1, 297) = 63.48, p<0.001) conditions, but pairwise comparisons showed no significant differences in response latencies across test sessions for either DNN_NR_ or T_NR_ conditions.

**Figure 3.**
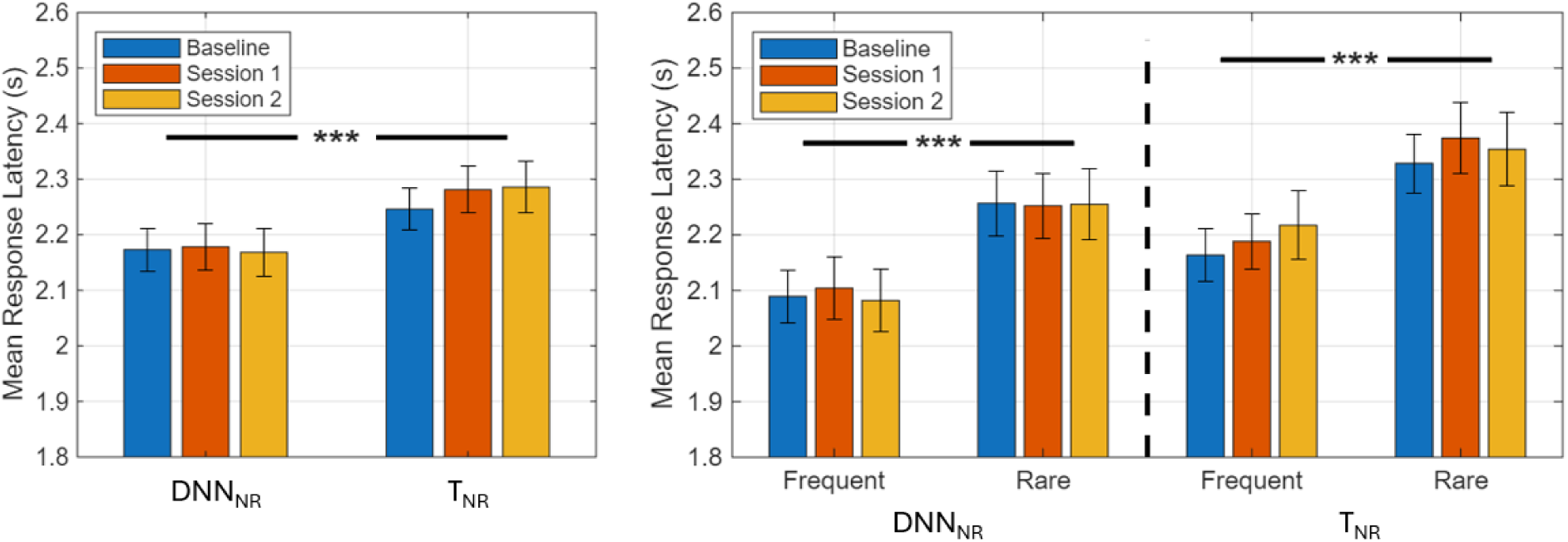
Mean and SEM target word response latency on the SSST by hearing aid condition (DNN_NR_, T_NR_) collapsed across lexical conditions (left) and separated by lexical condition (frequent, rare). *** <0.001.

### fNIRS Results

The fNIRS GLM analysis evaluated changes in HbO and HbR concentration over time with beta coefficients (as the dependent variable) estimated for each participant, session, fNIRS channel, hearing aid condition and lexical condition. Beta values reflect how well a modeled task-related response explains changes in the measured hemoglobin concentrations over the duration of the task. The LMM was used to examine the fixed effects of initial participant group assignment (DNN_NR_, T_NR_), session (Baseline, Session 1, Session 2), fNIRS channel (1 to 31), hearing aid condition (DNN_NR_, T_NR_), and lexical condition (frequent, rare) and random effects of individual participants on the beta values for both HbO and HbR. Subsequent pairwise comparisons were also conducted to evaluate the relations between fixed factors using marginal means of beta values with a Bonferroni correction for multiple comparisons. The results of the LMM are reported in Table 1 for both HbO and HbR, but only the outcomes from HbO will be illustrated in figures below. Significant main effects were observed for session, channel, and hearing aid condition, but no significant main effects were seen for participant group or lexical condition. Given the primary goal of this project was to evaluate the effect of hearing aid condition on behavioral and neural function, we will focus on those comparisons going forward. Figure 4A shows the overall main effect of hearing aid condition (F(1, 10410) = 28.512, p<0.001) in which DNN_NR_ led to reduced HbO as reflected by negative mean beta values. In contrast, T_NR_ resulted in increased HbO and positive beta values. Although there was no main effect for lexical condition, Figure 4B shows the results of pairwise comparisons for hearing aid condition and each lexical category, where a significant difference in mean beta values (DNN_NR_ - T_NR_) was observed for both frequent (MΔ = -0.031, CI [-0.045, -0.017], p<0.0001) and rare (MΔ=-0.024, CI [-0.038, -0.009], p=0.001) words. Finally, Figure 4C shows the in mean beta values for each hearing aid condition by test session. Pairwise comparisons showed significant differences between DNN_NR_ and T_NR_ at Baseline (MΔ = -0.039, CI [-0.056, -0.021], p<0.001) and Session 2 (MΔ= -0.042, CI [-0.056, -0.021], p<0.001) but not Session 1 (MΔ=-0.0002, CI [-0.019, 0.016], p=0.849).

**Table 1.** Results of linear mixed effect model for behavioral performance accuracy. Bold indicates significance at the *p*<0.05 level.

| **Fixed Effect** | **df** | **F** | ***p*** |
|---|---|---|---|
| Intercept | 1, 27 | 2015.820 | **<0.001** |
| Group | 1, 27 | 2.451 | 0.129 |
| Session | 2, 297 | 3.586 | **0.029** |
| HAProg | 1, 297 | 155.622 | **<0.001** |
| LexCond | 1, 297 | 15.772 | **<.0001** |
| Group * Session | 2, 297 | 0.067 | 0.935 |
| Group * HAProg | 1, 297 | 1.600 | 0.207 |
| Group * LexCond | 1, 297 | 1.404 | 0.237 |
| Session * HAProg | 2, 297 | 4.619 | **0.011** |
| Session * LexCond | 2, 297 | 0.263 | 0.769 |
| HAProg * LexCond | 1, 297 | 0.191 | 0.662 |
| Group * Session * HAProg | 2, 297 | 2.054 | 0.130 |
| Group * Session * LexCond | 2, 297 | 0.605 | 0.547 |
| Group * HAProg * LexCond | 1, 297 | 1.548 | 0.214 |
| Session * HAProg * LexCond | 2, 297 | 0.629 | 0.534 |
| Group * Session * HAProg * LexCond | 2, 297 | 0.232 | 0.793 |

**Figure 4.**
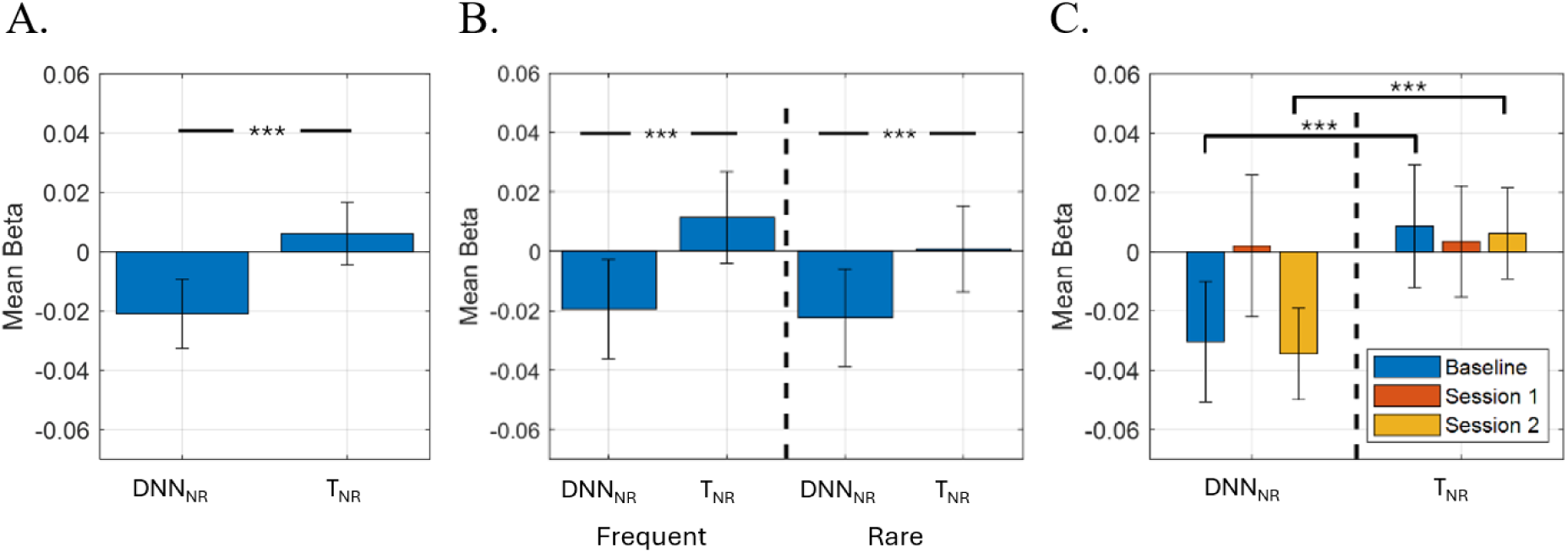
**A.** HbO mean beta values for DNN_NR_ and T_NR_ conditions collapsed across test session and lexical condition. **B.** Mean beta values by hearing aid and lexical condition. **C.** Mean beta values by hearing aid condition and session.

Figure 5 shows the cortical representation of the LMM paired comparisons highlighting fNIRS channels and cortical regions for which significant differences in mean beta values for DNN_NR_ and T_NR_ conditions were measured for each session and for all sessions combined. The quantitative results are also reported in Table 4. For each image, the threshold was set to project marginal mean differences (DNN_NR_ - T_NR_) in beta values that met the significance criterion of p<0.05, with gradations of blue representing reduced HbO for DNN_NR_ versus T_NR_ and red representing increased HbO. At baseline, when participants had no prior experience listening with the hearing devices or the two hearing aid settings, there was a significant reduction in HbO when completing the SSST task in the DNN_NR_ condition compared to the T_NR_ condition. The most robust reduction was recorded in the left superior temporal gyrus (CH2, MΔ = -0.171, CI [-0.257, -0.084], p<0.001), followed by left premotor/primary motor cortex (CH7, MΔ = -0.049, CI [-0.216, -0.016], p=0.023), right dorsolateral prefrontal cortex (CH26, MΔ = -0.072, CI [-0.175, -0.005], p=0.037), and right supramarginal gyrus (CH30, MΔ = -0.039, CI [-0.185, - 0.004], p=0.041). At session 1, an increase in HbO was observed for DNN_NR_ compared to T_NR_ in two channels corresponding to left dorsolateral prefrontal cortex (CH12, MΔ = 0.108, CI [0.016, 0.200], p=0.021) and frontal eye fields (CH16, MΔ = 0.080, CI [0.001, 0.159], p=0.047). Note that this session reflects the cross-over point of the take home trial when one group was randomized to use the DNN_NR_ hearing aid setting for four weeks and the other group used the T_NR_ hearing aid setting for the same time frame. By session 2, when both groups completed the take home trial and had experience using both hearing aid settings for four weeks each, the results were DNN_NR_ consistent with those from baseline testing where only reductions in HbO were measured for DNN_NR_ compared to TN T_NR_ R. Specifically, a significant reduction in HbO was observed in left pars opercularis or Broca’s area (CH9, MΔ = -0.106, CI [-0.196, -0.016], p=0.021), right anterior prefrontal cortex (CH20, MΔ = -0.098, CI [-0.195, -0.002], p=0.045), right dorsolateral prefrontal cortex (CH21, MΔ = -0.093, CI [-0.184, -0.002], p=0.044), and right supramarginal gyrus (CH28, MΔ = -0.094, CI [-0.185, -0.003], p=0.042). Finally, to evaluate a more global effect of hearing aid condition on HbO beta values, data from all sessions were included. Significant reductions were only observed in the right hemisphere with the most robust difference being in right supramarginal gyrus for two channels (CH28, MΔ = -0.085, CI [-0.141, -0.029], p=0.003 and CH30, MΔ = -0.057, CI [-0.113, -0.001], p=0.047) followed by the right dorsolateral prefrontal cortex (CH21, MΔ = -0.069, CI [-0.125, -0.014], p=0.015). Taken together, the fNIRS results reflect reduced neural recruitment and oxygen consumption when performing this challenging speech-in-noise task with DNN_NR_ versus T_NR_ in highly relevant cortical regions corresponding to auditory function (e.g., superior temporal gyrus), speech and language function (e.g., pars opercularis/Broca’s area, supramarginal gyrus), and cognitive function (e.g., dorsolateral prefrontal cortex (DLPFC), anterior prefrontal cortex).

**Figure 5.**
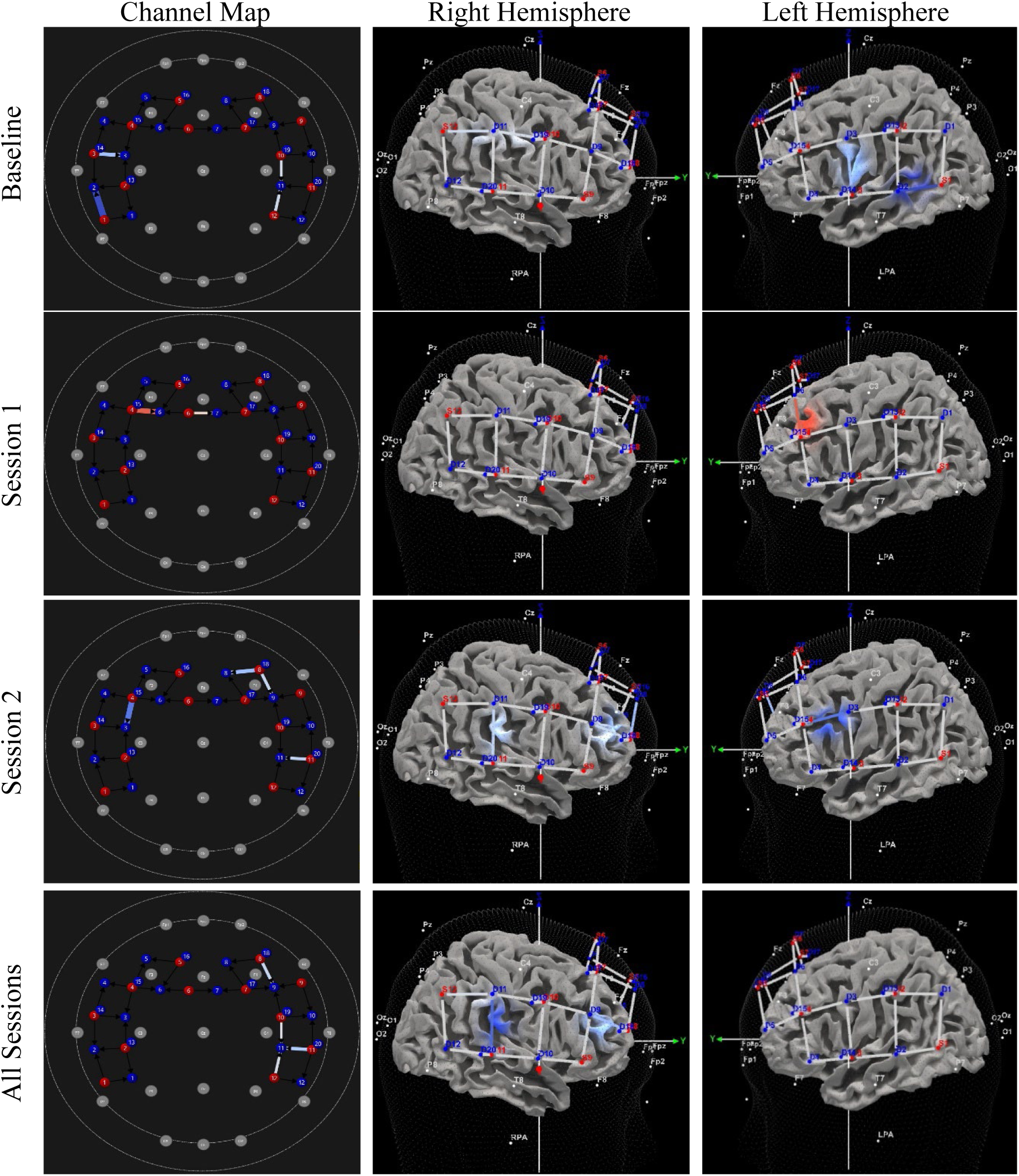
Channel maps and cortical renderings showing channels with significant pairwise comparisons at Baseline, Session 1, Session 2, and across All Sessions combined. Color indicates the signed estimated marginal mean difference (DNN_NR_ − T_NR_) for channels meeting the Bonferroni-adjusted criterion (*p* < 0.05), with blue reflecting lower HbO for DNN_NR_ than T_NR_ and red reflecting higher HbO for DNN_NR_ than T_NR_. Channel-level statistics are provided in Table 2. *** *p*≤0.0001

**Table 2.**
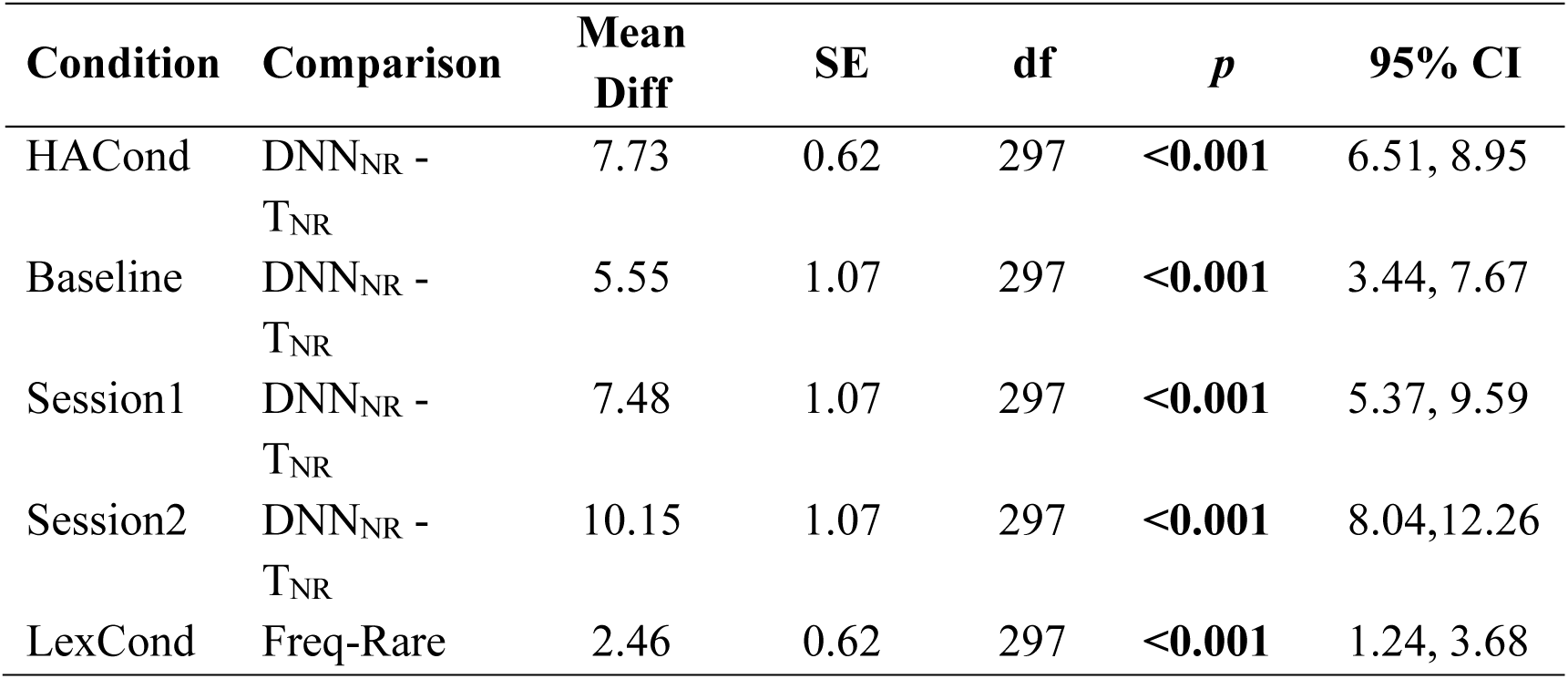
Pairwise comparisons with estimated marginal mean differences between HA conditions for fixed effects of HA condition, session, and lexical condition on behavioral performance accuracy with Bonferroni correction. Bold indicates significance at the *p*<0.001 level.

| **Condition** | **Comparison** | **Mean Diff** | **SE** | **df** | ***p*** | **95% CI** |
|---|---|---|---|---|---|---|
| HACond | DNN<sub>NR</sub> - T<sub>NR</sub> | 7.73 | 0.62 | 297 | **<0.001** | 6.51, 8.95 |
| Baseline | DNN<sub>NR</sub> - T<sub>NR</sub> | 5.55 | 1.07 | 297 | **<0.001** | 3.44, 7.67 |
| Session1 | DNN<sub>NR</sub> - T<sub>NR</sub> | 7.48 | 1.07 | 297 | **<0.001** | 5.37, 9.59 |
| Session2 | DNN<sub>NR</sub> - T<sub>NR</sub> | 10.15 | 1.07 | 297 | **<0.001** | 8.04,12.26 |
| LexCond | Freq-Rare | 2.46 | 0.62 | 297 | **<0.001** | 1.24, 3.68 |

**Table 3.** Results of the linear mixed effect model with GLM beta estimates for HbO and HbR as the dependent variable. Bold indicates significance as follows: * p<0.05, **p<0.01, ***p<0.001.

| **Fixed Effect** | **Chroma** | **df** | **F** | ***p*** |
|---|---|---|---|---|
| Group | HbO | 1, 27 | 0.036 | 0.851 |
| Session | HbO | **2, 10410** | **3.964** | **0.019\*** |
| Channel | HbO | **30, 10410** | **27.228** | **<0.001\*\*\*** |
| HA Condition | HbO | **1, 10410** | **28.512** | **<0.001\*\*\*** |
| Lexical Condition | HbO | 1,10410 | 1.695 | 0.193 |
| Group x Channel | HbO | **30, 10410** | **1.927** | **0.002\*\*** |
| Session x Channel | HbO | **60, 10410** | **1.547** | **0.004\*\*** |
| Session x HA Condition | HbO | **2, 10410** | **6.295** | **0.002\*\*** |
| Session x Lexical Condition | HbO | **2, 10410** | **4.721** | **0.009\*\*** |
| Channel x HA Condition | HbO | 30, 10410 | 0.727 | 0.861 |
| Group | HbR | 1, 27 | 0.78 | 0.385 |
| Session | HbR | 2, 10410 | 2.454 | 0.086 |
| Channel | HbR | **30, 10410** | **14.538** | **<0.001\*\*\*** |
| HA Condition | HbR | 1, 10410 | 1.14 | 0.286 |
| Lexical Condition | HbR | 1,10410 | 3.591 | 0.058 |
| Group x Channel | HbR | **30, 10410** | **2.747** | **<0.001\*\*\*** |
| Session x Channel | HbR | **60, 10410** | **1.685** | **<0.001\*\*\*** |
| Session x HA Condition | HbR | **2, 10410** | **11.891** | **<0.001\*\*\*** |
| Session x Lexical Condition | HbR | 2, 10410 | 0.127 | 0.881 |
| Channel x HA Condition | HbR | **30, 10410** | **1.77** | **0.006\*\*** |
| Random Effects | Variance | SE |  |  |
| Subject Intercept | 0.008 | 0.002 |  |  |
| Residual | 0.071 | 0.001 |  |  |

**Table 4.** Results of linear mixed effect model pairwise comparisons of hearing aid condition by channel. Only channels with significant differences between HbO mean beta estimates for DNN_NR_ versus T_NR_ at each session and for all sessions combined are reported. Bonferroni correction for multiple comparisons applied to *p* values.

| ***Baseline*** |  |  |  |  |  |
| **Channel** | Cortical Region | DNN<sub>NR</sub> β Mean (SE) | T<sub>NR</sub> β Mean (SE) | Mean Difference DNN<sub>NR</sub> – T<sub>NR</sub> (SE) | Adjusted *p* value |
|---|---|---|---|---|---|
| **CH2** | L Sup Temp Gyrus | -0.102 (0.04) | 0.068 (0.04) | -0.171 (0.05) | <0.001 |
| **CH7** | L Pre/Primary Motor | -0.043 (0.04) | 0.006 (0.04) | -0.049 (0.05) | 0.023 |
| **CH26** | R DLPFC | -0.045 (0.04) | 0.027 (0.04) | -0.072 (0.05) | 0.037 |
| **CH30** | R Supramarginal Gyrus | -0.052 (0.04) | -0.013 (0.04) | -0.039 (0.0) | 0.041 |
| ***Session 1*** |  |  |  |  |  |
| **Channel** | Cortical Region | DNN<sub>NR</sub> β Mean (SE) | T<sub>NR</sub> β Mean (SE) | Mean Difference DNN<sub>NR</sub> – T<sub>NR</sub> (SE) | Adjusted *p* value |
| **CH12** | L DLPFC | 0.120 (0.04) | 0.012 (0.04) | 0.108 (0.05) | 0.021 |
| **CH16** | Frontal Eye Fields | 0.211 (0.04) | 0.131 (0.04) | 0.080 (0.05) | 0.047 |
| ***Session 2*** |  |  |  |  |  |
| **Channel** | Cortical Region | DNN<sub>NR</sub> β Mean (SE) | T<sub>NR</sub> β Mean (SE) | Mean Difference DNN<sub>NR</sub> – T<sub>NR</sub> (SE) | Adjusted *p* value |
| **CH9** | L pars opercularis (Broca’s) | -0.002 (0.04) | 0.104 (0.04) | -0.106 (0.05) | 0.021 |
| **CH20** | R Ant Prefrontal | -0.091 (0.04) | 0.007 (0.04) | -0.098 (0.05) | 0.045 |
| **CH21** | R DLPFC | -0.060 (0.04) | 0.033 (0.04) | -0.093 (0.05) | 0.044 |
| **CH28** | R Supramarginal Gyrus | -0.090 (0.04) | 0.004 (0.04) | -0.094 (0.05) | 0.042 |
| ***All Sessions*** |  |  |  |  |  |
| **Channel** | Cortical Region | DNN<sub>NR</sub> β Mean (SE) | T<sub>NR</sub> β Mean (SE) | Mean Difference DNN<sub>NR</sub> – T<sub>NR</sub> (SE) | Adjusted *p* value |
| **CH21** | R DLPFC | -0.028 (0.03) | 0.041 (0.03) | -0.069 (0.03) | 0.015 |
| **CH28** | R Supramarginal Gyrus | -0.061 (0.03) | 0.024 (0.03) | -0.085 (0.03) | 0.003 |
| **CH30** | R Supramarginal Gyrus | -0.034 (0.03) | 0.023 (0.03) | -0.057 (0.03) | 0.047 |

### EEG Results

The concurrent EEG measures obtained simultaneously with fNIRS were evaluated using a time-frequency analysis to compute spectral power for oscillation bands of delta (1-4 Hz), theta (5-7 Hz), alpha (8-13 Hz), beta (14-29 Hz), and gamma (30-50 Hz) for each electrode, hearing aid condition, and session. Time-frequency data were analyzed with parametric paired *t*-tests to evaluate the primary comparison between the DNN_NR_ and T_NR_ hearing aid conditions. Results of the paired *t*-test comparisons are illustrated in Figure 6 and reported quantitatively in Table 5. Cortical representations show t-values plotted relative to electrode locations with significant differences (*p*<0.05) in spectral power between DNN_NR_ and T_NR_ conditions. In all cases, DNN_NR_ produced greater spectral power than T_NR_ conditions, as indicated by positive t-values. At baseline, significant increases for DNN_NR_ were observed for theta band at T8, (right auditory cortex), TP10 (right temporoparietal junction), FT10 (right inferior frontal cortex), F3 (left dorsolateral prefrontal cortex), and P3 (left angular gyrus). For alpha, significant differences at baseline were also observed at T8 (right auditory cortex) and F8 (right inferior frontal cortex) as well as F3 (left dorsolateral prefrontal cortex). At session 1, DNN_NR_ showed greater beta power at T8 (right auditory cortex) and greater gamma power at P3 (left angular gyrus.). At session 2, there were no significant differences recorded for any electrodes and thus no images are shown. Finally, to gain an appreciation for the overall effect of DNN_NR_ versus T_NR_ on neural oscillations, responses were evaluated across all sessions with significant increases observed in right auditory cortex (T8) for both alpha and beta bands and in inferior frontal cortex (F8) for alpha. Collectively, differences between the two hearing aid conditions consistently reflected greater spectral power for DNN_NR_ than T_NR_, suggesting that DNN_NR_ alters the recruitment of neural resources in auditory, cognitive, and speech and language cortical regions to support speech processing in noise.

**Figure 6.**
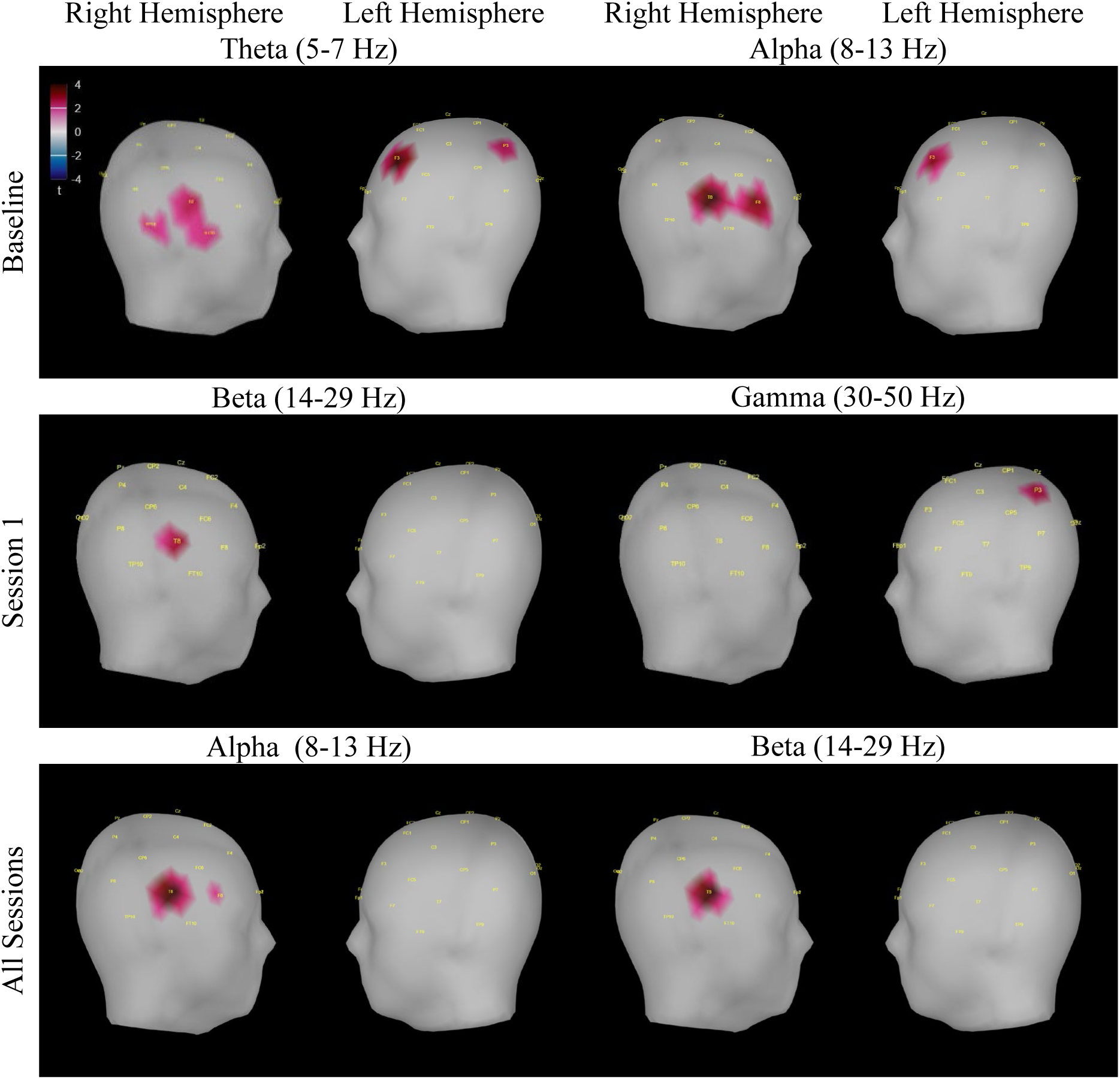
Time-frequency parametric paired t-test results showing electrode channels at oscillatory bands with significant difference between DNN_NR_ and T_NR_ conditions for Baseline, Session 1, and All Sessions combined. No significant channels were measured for Session 2. Color scale corresponds to t-values meeting the significance criterion of p<0.05, with gradients of red indicating greater spectral power for DNN_NR_ versus T_NR_.

**Table 5.** Paired t-test results comparing time-frequency responses between DNN_NR_ and T_NR_ hearing aid conditions across sessions. Only electrodes showing significant differences (p ≤ 0.05) between conditions are reported.

| **Session/ Electrode** | **Theta** |  |  | **Alpha** |  |  | **Beta** |  |  | **Gamma** |  |  |
|  | df | t | *p* | df | t | *p* | df | t | *p* | df | t | *p* |
|---|---|---|---|---|---|---|---|---|---|---|---|---|
| ***Baseline*** |  |  |  |  |  |  |  |  |  |  |  |  |
| F3 | 27 | 3.76 | <0.001 | 27 | 2.13 | 0.04 |  |  |  |  |  |  |
| P3 | 27 | 2.48 | 0.02 | 27 |  |  |  |  |  |  |  |  |
| TP10 | 27 | 2.09 | 0.05 | 27 |  |  |  |  |  |  |  |  |
| T8 | 27 | 2.60 | 0.02 | 27 | 2.86 | 0.01 |  |  |  |  |  |  |
| FT10 | 27 | 2.11 | 0.04 | 27 |  |  |  |  |  |  |  |  |
| F8 | 27 |  |  | 27 | 3.00 | 0.01 |  |  |  |  |  |  |
| ***Session 1*** |  |  |  |  |  |  |  |  |  |  |  |  |
| P3 |  |  |  |  |  |  |  |  |  | 27 | 2.14 | 0.04 |
| T8 |  |  |  |  |  |  | 27 | 3.21 | 0.003 |  |  |  |
| ***Session 2*** |  |  |  |  |  |  |  |  |  |  |  |  |
| N.A. |  |  |  |  |  |  |  |  |  |  |  |  |
| ***All Sessions*** |  |  |  |  |  |  |  |  |  |  |  |  |
| T8 |  |  |  | 82 | 3.12 | 0.002 | 82 | 2.13 | 0.04 |  |  |  |
| F8 |  |  |  | 82 | 2.00 | 0.05 |  |  |  |  |  |  |

### LEAP Results

The DNN_NR_ advantages indicated in the SSST were mirrored by 3.13 to 1 preference in the LEAP task for DNN_NR_ over T_NR_ during multi-person active conversation as shown in Figure 7. In this figure, the number of participant judgments is plotted by test session, the average across test session, and parsed by response category (i.e., preference for DNN_NR_, T_NR_, no preference, no difference). Preference selections differed significantly overall after accounting for repeated observations within participants (Wald χ²(3) = 46.84, p < .001). Preference for DNN_NR_ was selected most frequently, accounting for 50 of 87 selections (57%), compared with 16 selections for T_NR_ (18%), 7 for no preference (8.0%), and 14 for hear no difference (16.1%).

**Figure 7.**
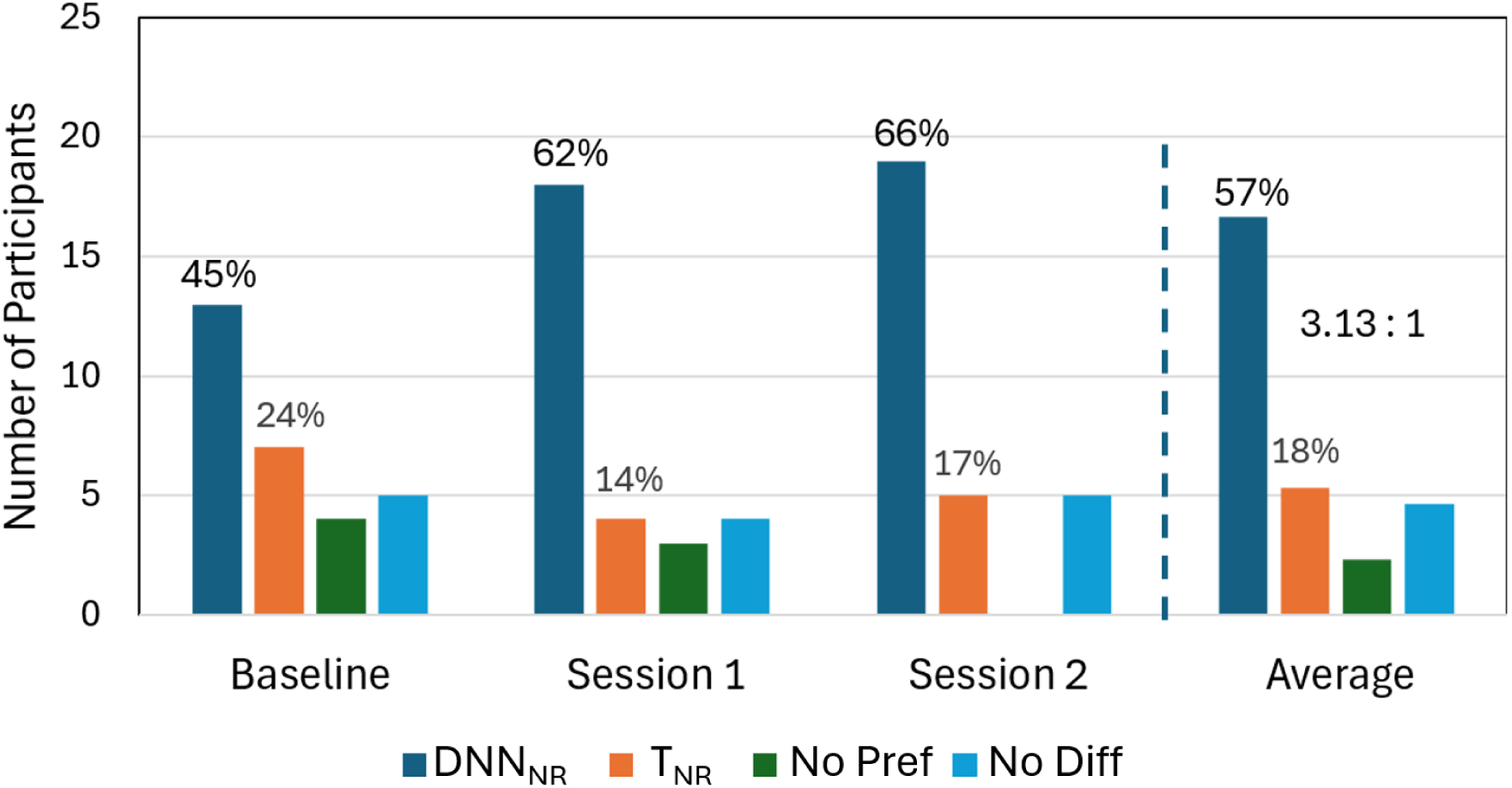
Result of preference selections during the LEAP task for each session and averaged over sessions

Descriptively, preference for DNN_NR_ increased from 45% at Baseline to 62% in Session 1 and 65% in Session 2. This increase, however, was not statistically significant (Cochran’s Q(2) = 1.94, p = 0.380). The overall four-category preference distribution likewise did not differ significantly across sessions (participant-preserving permutation p = 0.321) or between the DNN_NR_ and T_NR_ groups (participant-level permutation p = 0.607). Eleven participants (37.9%) maintained the same preference across all three sessions.

## Discussion

This study compared two hearing-aid noise-reduction strategies in older, experienced hearing-aid users during a demanding speech-stream segregation task and a live conversational preference assessment. Relative to T_NR_, DNN_NR_ produced higher target-word accuracy and faster responses, and the accuracy advantage increased across sessions. Frequent words were generally identified more accurately and rapidly than rare words. DNN_NR_ was also associated with generally lower task-related oxygenated-hemoglobin (HbO) GLM beta estimates and greater power in selected EEG frequency bands and scalp locations. During live conversation, participants preferred DNN_NR_ over T_NR_ by 3.1 to 1. Collectively, these results show converging behavioral, hemodynamic, electrophysiological, and preference advantages for DNN_NR_ relative to T_NR_. These results are among the first showing an advantage for DNN_NR_ -based noise management compared to traditional noise management using concurrent behavioral and neural measures among real life users of commercially available hearing aids.

The behavioral results provide the most direct evidence of an DNN_NR_ advantage under the acoustic conditions tested. Target-word accuracy was approximately 7.7% higher with DNN_NR_ overall, and response times were significantly faster. The concurrent gains in both accuracy and response speed indicate that the DNN_NR_ advantage was not achieved through a speed–accuracy tradeoff. This result is notable because conventional hearing-aid noise reduction has been shown more consistently to improve listening comfort or physiological indices of demand than speech-recognition accuracy (Fiedler et al., 2021; Ohlenforst et al., 2017). Response latency reflects decision time along with nondecision components, such as stimulus encoding and response execution. In spoken-word tasks, lexical activation and competition may also influence recognition speed (Luce & Pisoni, 1998; Ratcliff & McKoon, 2008). While the present latency difference does not, by itself, identify the processing stage affected by hearing-aid configuration, the combination of higher accuracy and faster responses demonstrates that DNN_NR_ supported more effective speech-in-noise performance during the SSST.

The DNN_NR_ – T_NR_ accuracy difference increased from approximately 5.5% at baseline to 10.2% at Session 2. This pattern may reflect increasing familiarity with the acoustic cues available through DNN_NR_ or acclimatization during field use. Hearing aid configuration-specific learning is plausible if repeated exposure helped participants use the spatial, spectral, or temporal characteristics of one processing strategy more effectively. However, given that participants repeated the SSST across three sessions and experienced both strategies during the crossover trial, we were not able to separate effects of practice, acclimatization, in-field sequence, and carryover effects as potential sources of the increasing DNN_NR_ – T_NR_ performance difference across repeated sessions.

Lexical word frequency provided an additional probe of speech-processing demands. Frequent words were identified more accurately overall and elicited faster response times than rare words, consistent with evidence that lexical frequency influences spoken-word recognition, particularly when the acoustic signal is degraded (Helfer & Jesse, 2015). Frequent-word accuracy exceeded rare-word accuracy for T_NR_ at baseline and Session 1, whereas the corresponding within-condition comparisons were not significant for DNN_NR_. Under degraded listening conditions, listeners can draw on lexical and linguistic knowledge to help resolve incomplete sensory input (Helfer & Jesse, 2015; Shinn-Cunningham & Best, 2008). If signal processing with DNN_NR_ provides a more usable target-speech representation, it may reduce the reliance on lexical access to perform the task and lead to a negligible lexical-frequency difference in performance, as observed here.

The fNIRS results provide evidence that the hearing aid strategies were associated with different task-related hemodynamic responses. HbO GLM beta estimates were lower with DNN_NR_ overall, with significant differences between DNN_NR_ and T_NR_ at baseline and Session 2. Channel-level findings identified scalp locations estimated to sample regions of superior temporal, supramarginal, inferior frontal/pars opercularis, dorsolateral prefrontal, and anterior prefrontal cortices. These regions contribute broadly to auditory analysis, phonological and lexical processing, attentional control, and the integration of degraded speech. Across sessions, lower DNN_NR_ HbO estimates were observed in channels overlying right dorsolateral prefrontal and supramarginal regions. The overall pattern is consistent with previous fNIRS studies reporting lower prefrontal oxygenation responses under improved listening conditions or with beneficial hearing-aid processing (Rovetti et al., 2019; Vaisberg et al., 2024), including the same DNN_NR_ (Vaisberg et al., 2025) as implemented in the current study.

Lower HbO GLM beta values indicate lower or altered task-related hemodynamic response magnitude but are not direct measures of cerebral oxygen consumption. Within that context, the present pattern is compatible with less extensive hemodynamic recruitment during performance with DNN_NR_. Notably, this pattern showed some variation across the crossover period. At Baseline and Session 2, the DNN_NR_ - T_NR_ mean beta difference showed significantly lower HbO beta estimates for DNN_NR_ relative to T_NR_. At Session 1, however, the overall DNN_NR_ – T_NR_ difference was absent. This deviation may reflect temporary changes in neural processing associated with participants’ in-field experience, task strategy, and/or adaptation to the hearing-aid signal processing strategies. Overall, the fNIRS results suggest that better DNN_NR_ performance was accompanied by a generally smaller HbO response across the measured network, with the magnitude and direction of that difference varying across sessions and cortical coverage.

The EEG results complement the fNIRS results by showing hearing-aid related differences in spectral power. At baseline, DNN_NR_ produced greater theta power in cortical regions measured at frontal and temporal electrodes in both left and right hemispheres and greater alpha power in regions measured primarily at right temporal and frontal electrodes. At Session 1, DNN_NR_ produced greater beta and gamma power than T_NR_ at select electrode sites. No significant DNN_NR_ – T_NR_ EEG differences were detected at Session 2. Across sessions, DNN_NR_ was associated with greater alpha and beta power as measured from right hemisphere temporal and frontal electrodes. Because these analyses were performed at the sensor level and not through source localization, the cortical generators estimated to produce these spectral differences can only be approximated relative to scalp recording sites.

The functional significance of these differences likely reflects overlapping auditory, cognitive and linguistic processes. Theta-range activity has been linked to speech-envelope tracking and syllabic parsing, as well as to frontal cognitive control (Cavanagh & Frank, 2014; Doelling et al., 2014; Etard & Reichenbach, 2019; Nigbur et al., 2011; Pagnotta et al., 2024; Viswanathan et al., 2019), whereas alpha modulation has been associated with auditory attentional allocation and suppression/gating of task-irrelevant information (Fiedler et al., 2021; Haro et al., 2022; Wöstmann et al., 2019). Beta activity has been linked to target-speech selection and maintenance or prediction of task-relevant auditory-linguistic representations (Gao et al., 2017; Lewis & Bastiaansen, 2015; Weisz et al., 2020), whereas gamma activity may reflect aspects of rapid acoustic/phonetic processing or target-speech representation (Giraud & Poeppel, 2012; Gross et al., 2013; Viswanathan et al., 2019). Importantly, these spectral band functional associations are strongly dependent on task demands, timing, and scalp distribution, and may reveal an increase or decrease as listening conditions change (e.g., Fiedler et al., 2021). Nonetheless, the present EEG results show that DNN_NR_ conditions altered band-limited electrophysiological activity at selected sites, with a pattern potentially involving attention, suppression of competing information, prediction, and target-stream processing. The absence of significant differences at Session 2 indicates that these oscillatory effects may be less stable than those observed for HbO beta estimates following completion of the field trial.

The multimodal pattern of the neural results is robust and informative. The observation that better accuracy and faster responses with DNN_NR_ occur alongside generally lower HbO response magnitude but greater power in selected EEG bands is not physiologically contradictory but functionally revealing. EEG indexes rapid electrical activity within neuronal populations, whereas fNIRS measures a slower vascular response indirectly associated with neural activity; the modalities therefore characterize different physiological processes and timescales (Li et al., 2022). Greater oscillatory power in selected bands can coexist with a smaller hemodynamic response if information processing becomes more selectively allocated or differently organized. In this context, the combined pattern is compatible with more focused attentional allocation, stronger suppression of irrelevant acoustic information, or more effective segregation of the target speech stream under DNN_NR_ than T_NR._ Rather than representing uniformly “more” or “less” brain activity, the results indicate that the two noise-reduction strategies were associated with different patterns of electrophysiological organization and cortical hemodynamic recruitment during speech-in-noise processing.

The LEAP results extend the laboratory results to a more naturalistic listening context. During live three-person conversation in diffuse background noise, DNN_NR_ was preferred over T_NR_ by 3.1 to 1. This group-level preference for DNN_NR_ over T_NR_ indicates that the difference between hearing aid conditions was perceptually meaningful during interactive communication. Preference could reflect speech clarity, listening comfort, sound quality, spatial focus, or perceived ease, none of which was isolated by the binary choice measure. Nonetheless, the direction of the LEAP preference converged with the SSST performance advantage and supports the value of evaluating advanced hearing-aid signal processing through both controlled performance measures and ecologically representative listening tasks.

Although the overall results have important implications regarding the impact of the hearing aid technology on auditory performance and related neural function, several limitations constrain their interpretation and generalizability. The sample size was modest and consisted of older, cognitively screened, experienced hearing-aid users, limiting generalization to younger adults, new users, and listeners with different hearing-loss profiles. Individualized target-to-noise ratios of the signals used in the SSST were meant to reduce floor and ceiling effects, they may affect comparisons with studies using fixed acoustic conditions. Repeated testing and the crossover design limited separation of processing-condition effects from practice, acclimatization, order, and carryover. The LEAP task revealed differences in listening preference for DNN_NR_ and T_NR,_ but since subjective measures of listening effort were not obtained, it is unknown how preference and performance related to potential changes in listening effort.

By the nature of the methodology, fNIRS was restricted primarily to superficial cortex, and its channel labels represent estimated cortical coverage. Likewise, the 32-channel EEG montage supported sensor-level rather than source-localized inference, thus limiting interpretation to electrode sites rather than specific cortical locations. The number of channel-, electrode-, frequency-, and session-level comparisons also increases the importance of replication of future investigations. These limitations were partially offset by the opportunity to collect fNIRS and EEG data simultaneously. Finally, DNN_NR_ and T_NR_ were signal-processing strategies employed in a commercial hearing aid, where DNN_NR_ combined DNN_NR_ with fixed directionality and T_NR_ used adaptive directionality and conventional noise management. Thus, the observed effects cannot be attributed to DNN_NR_ alone as an independent process.

In summary, DNN_NR_ supported more accurate and faster speech-in-noise performance than T_NR_, and its accuracy advantage increased across repeated sessions spanning eight weeks. Frequent words were generally easier and faster to identify, while the within-condition accuracy pattern suggested a reduced influence of lexical frequency under DNN_NR_. Better behavioral performance was accompanied by generally lower, session-dependent fNIRS-measured hemodynamic activity and greater power in selected EEG frequency bands and scalp sites. DNN_NR_ was also strongly preferred during live conversation. Together, these findings indicate that the two hearing-aid noise-reduction programs differed in behavioral effectiveness and in the neural responses accompanying a challenging speech-in-noise task. These results extend the growing evidence for the benefits of DNN_NR_ by demonstrating concurrent advantages across behavioral, neurophysiological, and preference-based outcome measures. These findings also strengthen the emerging role of fNIRS as a method for characterizing neural impacts of hearing aid signal processing. The multimodal pattern is consistent with differences in attentional allocation, suppression of irrelevant information, and speech-stream processing and provides a basis for future studies designed to evaluate whether these effects generalize to more realistic listening environments and how measures of listening effort may be incorporated.

## Acknowledgements

The authors wish to thank members of the CTRC team for assistance with data collection and for participation in the LEAP task. We also thank Dr. Karen Helfer for generously sharing the TVM corpus. This work was supported by a grant to the University of Central Florida from the Sonova United States Corporate Services, LLC.

